# Sorting of a Type II Secretion System-dependent lipoprotein destined for the cell surface of *Acinetobacter baumannii*

**DOI:** 10.64898/2026.12.20.775665

**Authors:** Cameron S. Roberts, Maria Sandkvist

## Abstract

Lipoproteins are produced as precursor proteins with a signal peptide containing a lipobox. Within the lipobox, an invariant cysteine residue is modified with acyl chains facilitating membrane association once exported by the Sec machinery. Lipoproteins are often trafficked to the inner leaflet of the outer membrane in Gram-negative bacteria, but some remain anchored to the inner membrane if an avoidance signal is present C-terminal of the acylated cysteine. Still others make their way to the cell surface, but the mechanism of trafficking this last subset of proteins is relatively understudied. Here, we investigate sorting requirements for Type II Secretion System (T2SS)-dependent lipoproteins in *Acinetobacter baumannii* using the adhesin InvL as a model substrate. We demonstrate that although InvL is initially localized to the inner membrane, when it is produced with an avoidance signal it is not recognized for secretion and remains at this site. Concurrently, when InvL is produced with the sorting sequence from a lipoprotein normally localized to the inner leaflet of the outer membrane, it is also mislocalized. We hypothesize that there are at least three unique lipoprotein sorting sequences in *A. baumannii* and we show that the localization of lipoprotein pathway (Lol), which is involved in trafficking lipoproteins across the periplasm to the inner leaflet of the outer membrane, is likely not involved in InvL biogenesis. Instead, we demonstrate a role for the PDZ domain of GspC using a novel application of the split NanoLuc HiBit technology, shedding light on lipoprotein trafficking in an important nosocomial pathogen.

**Importance:** Mechanisms of lipoprotein localization have been well studied in the model organism *Escherichia coli* and the proteins involved may be promising novel antibiotic targets. In comparison, research characterizing lipoprotein trafficking in other Gram-negative species such as *Acinetobacter baumannii* has been more limited. Even still, lipoprotein trafficking across the outer membrane is not well understood for any Gram-negative bacterium. This study deepens our understanding of one mechanism of lipoprotein surface localization, which is mediated by the large, multicomponent T2SS nanomachine.

## Introduction

Bacterial lipoproteins are a diverse group of proteins that mediate cell adhesion, modulate the host immune system, help acquire nutrients, and deliver virulence factors (1-4). In Gram-negative species lipoproteins are produced as precursor proteins with a signal peptide containing a conserved lipobox ([LVI][ASTVI][GAS][C) with the invariant cysteine posttranslationally modified by three different enzymes (Lgt, Lsp, and Lnt) resulting in the acylation of the cysteine and removal of the signal peptide (5). C-terminal to the lipobox is a sorting signal that has been demonstrated to direct the passenger protein’s eventual subcellular localization (5-7). Following translocation across the inner membrane, the mature N-terminally acylated lipoproteins are subsequently trafficked to the inner leaflet of the outer membrane by the Localization of lipoprotein (Lol) pathway or retained at the inner membrane if a Lol avoidance signal is present (8-10). A subset of lipoproteins is localized to the cell surface where they associate with the outer leaflet of the outer membrane (11). Mechanisms of lipoprotein surface localization are less characterized in comparison to the Lol pathway.

The Type II Secretion System (T2SS) is a multicomponent nanomachine that spans the entirety of the cell envelope in Gram-negative bacteria (12). The T2SS consists of 13-15 core components, which in *A. baumannii* is constituted by the cytoplasmic ATPase GspE, the inner membrane complex GspCFLMN, pseudopilins GspHIJK, and an outer membrane secretin GspD (13). GspC is a multidomain protein that links the inner membrane complex to GspD (12). The T2SS has classically been studied due to its role in secretion of soluble effector proteins such as cholera toxin, the causative agent of the disease cholera (14, 15). This system is somewhat unique in that it transports fully folded effectors from the periplasmic space after they initially cross the inner membrane via the Sec machinery, which allows for diverse posttranslational modifications such as disulfide bond formation or addition of acyl groups (12). It is understood that this two-step process necessitates recognition of fully folded substrates (16, 17). As such, a single identifiable secretion signal is not conserved amongst T2SS-dependent effectors. In addition to soluble substrates like cholera toxin, the T2SS has long been understood to transport acylated proteins, or lipoproteins (18), to the cell surface and extracellular space, but distinct mechanisms of lipoprotein transport are just beginning to be appreciated. The classical example of T2SS-dependent lipoprotein is the pullulan-degrading pullulanase (PulA) from *Klebsiella pneumoniae* (18). More recently the adhesion protein InvL from *Acinetobacter baumannii* has been characterized as a T2SS-dependent lipoprotein (1). We previously demonstrated that InvL, but not soluble effectors such as CpaA and LipA, specifically require the inner membrane component GspN for efficient surface localization (19). GspN adopts a Repeating β-groove fold (RBG), indicative of phospholipid transporters (20, 21) that might recognize lipoproteins through their N-terminal lipid. Indeed, *in silico* and *in vitro* experimental evidence indicate that this type of fold binds phospholipids (22, 23).

Here, we employ sucrose density centrifugation and surface detection assays to determine the subcellular localization of InvL when expressed with native and nonnative signal peptides or expressed in different genetic backgrounds. We demonstrate that the sorting sequence of InvL allows for recognition by the T2SS at the inner membrane thus bypassing the Lol pathway. Finally, we demonstrate that in addition to GspN, InvL requires the PDZ domain of GspC for efficient surface localization, a domain not required for transport of a soluble effector. We go on to propose a preliminary model for T2SS-dependent lipoprotein trafficking to the cell surface where a unique sorting signal allows for avoidance of the Lol pathway but license to leave the inner membrane via the T2SS, likely mediated through GspN. In a manner akin to the LolA-LolB handoff, GspN might pass bound lipoproteins to the PDZ domain of GspC before their outer membrane translocation. While not all surface lipoproteins produced by Gram-negative bacteria utilize the T2SS, we anticipate conserved molecular mechanisms could exist across diverse transport machineries to shield the acyl tails of lipoproteins during transit of the soluble periplasmic space.

## Results

### InvL is retained in the inner membrane in the absence of GspN

The lipoprotein InvL was previously shown to depend on the T2SS for efficient outer membrane translocation and surface localization (1, 19). In our previous work, we determined that in the absence of the inner membrane component GspN, InvL accumulates intracellularly as it was protected from proteolysis when intact cells were treated with proteinase K. However, the subcellular localization of InvL in this mutant strain was not further determined. Here, we isolated total membranes from wild-type (WT) and Δ*gspN* mutant cells expressing InvL and subjected them to sucrose density centrifugation to separate inner and outer membranes (**Figure 1A** and **1B**). In WT cells, InvL was localized to the fraction containing the majority of lipooligosaccharides (LOS) as determined by SDS-PAGE and Emerald 488 glycostaining, consistent with InvL surface localization as demonstrated previously (19). In contrast, when InvL was expressed in Δ*gspN* mutant cells, InvL was detected in fractions containing the majority of NADH dehydrogenase activity as assessed by NADH conversion to NAD^+^ demonstrating that InvL is retained in the inner membrane in this mutant background.

**Figure 1.**
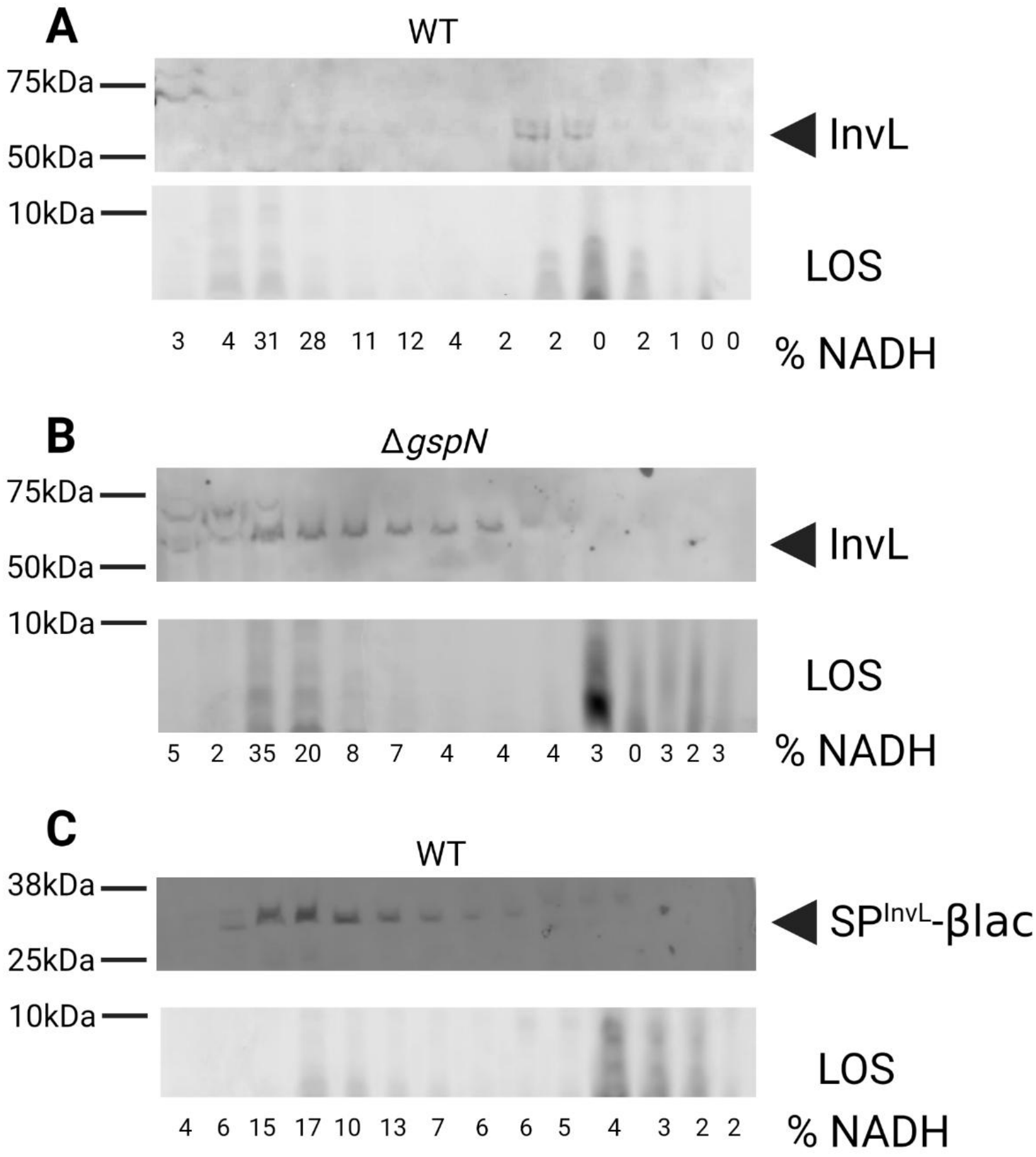
InvL is retained in the inner membrane in the absence of GspN. Total membranes were isolated from WT (**A**) or Δ*gspN* mutant (**B**) cells expressing InvL-His (induced with 10 µM IPTG) and separated into inner and outer membranes by sucrose density centrifugation. WT cells expressing SP^InvL^-βlac (50 µM IPTG) were also analyzed (**C**). Fractions were collected from the top of the gradient and subjected to sodium dodecyl sulfate-polyacrylamide gel electrophoresis (SDS-PAGE), transferred to a nitrocellulose membrane, and blotted with anti-His6 or anti-β-lactamase antibodies. Positions of molecular mass markers, InvL, and SP^InvL^-βlac are indicated. As a marker for outer membrane, fractions were also subjected to SDS-PAGE and imaged with Pro-Q Emerald 488 to visualize lipooligosaccharides (LOS) as indicated. As a marker for inner membrane, fractions were assessed for NADH oxidase activity where each fraction is represented as a percent of the total activity of all fractions (% NADH).

In a complementary experiment, we swapped the signal peptide of the normally periplasmic protein β-lactamase with the signal peptide, lipobox including cysteine residue, and the glycine rich sorting sequence ‘GGGGD’ of InvL, generating SP^InvL^-βlac. We first determined that SP^InvL^-βlac was localized to the membrane fraction by isolating total membrane of lysed cells from soluble material and subjecting the fractions to SDS-PAGE and western blotting using anti-β-lactamase (**Sup. Figure 1**). As a control, we also analyzed the localization of WT periplasmic β-lactamase and, as predicted, observed its presence in the soluble material. To further determine the specific location of SP^InvL^-βlac, we separated the inner and outer membranes by sucrose density centrifugation. When we analyzed the collected fractions using anti-β-lactamase antibodies, the majority of SP^InvL^-βlac was found in fractions containing NADH dehydrogenase activity (**Figure 1C**). When we previously analyzed similarly engineered constructs where the inner membrane lipoprotein LirL or the periplasmic facing outer membrane lipoprotein Pal were fused with the signal peptide, lipobox, and sorting sequence from InvL, these chimeras were also not surface localized (19). We speculate that this is due to inefficient recognition of these chimeric constructs and SP^InvL^-βlac by the T2SS suggesting that additional information (i.e. a secretion signal) is encoded within the proteins such as InvL to be successfully secreted by the T2SS as we previously demonstrated for a surface protein from *V. cholerae* (16). Collectively, these data suggest that when proteins are produced with the signal peptide and sorting sequence of InvL, they are retained in the inner membrane in the absence of recognition by, or the transport capacity of, the T2SS.

### InvL is mislocalized when expressed with alternative sorting sequences

We previously demonstrated that InvL is not surface localized when expressed with the signal peptide and sorting sequence from Pal (19, 24). To evaluate the subcellular localization of SP^Pal^-InvL, we expressed this construct in WT cells, isolated the membrane fraction from soluble material, and assessed localization via SDS-PAGE and western blotting where we observed SP^Pal^-InvL in the membrane fraction (**Sup. Figure 2**). We then subjected the membrane fraction to sucrose density centrifugation (**Figure 2A**). The majority of SP^Pal^-InvL was detected in fractions containing outer membrane content demonstrating that when expressed with the signal peptide and sorting sequence from Pal, InvL mislocalizes to the periplasmic facing side of the outer membrane. From this location, it is apparently not recognized for outer membrane translocation by the T2SS. In addition to the sorting sequence of Pal, we have also demonstrated that the signal peptide and sorting sequence of LirL does not allow for the efficient surface localization of InvL (19, 24). To gain insight into the subcellular localization of SP^LirL^-InvL, we similarly validated membrane localization in WT *A. baumannii* expressing this construct (**Sup. Figure 2B**) and subjected it to sucrose density centrifugation. We observed the majority of SP^LirL^-InvL to localize to the inner membrane fraction (**Figure 2B**). Evidently the sorting sequence from LirL prevents the efficient recognition of InvL by the T2SS even though the protein remains associated with the inner membrane.

**Figure 2.**
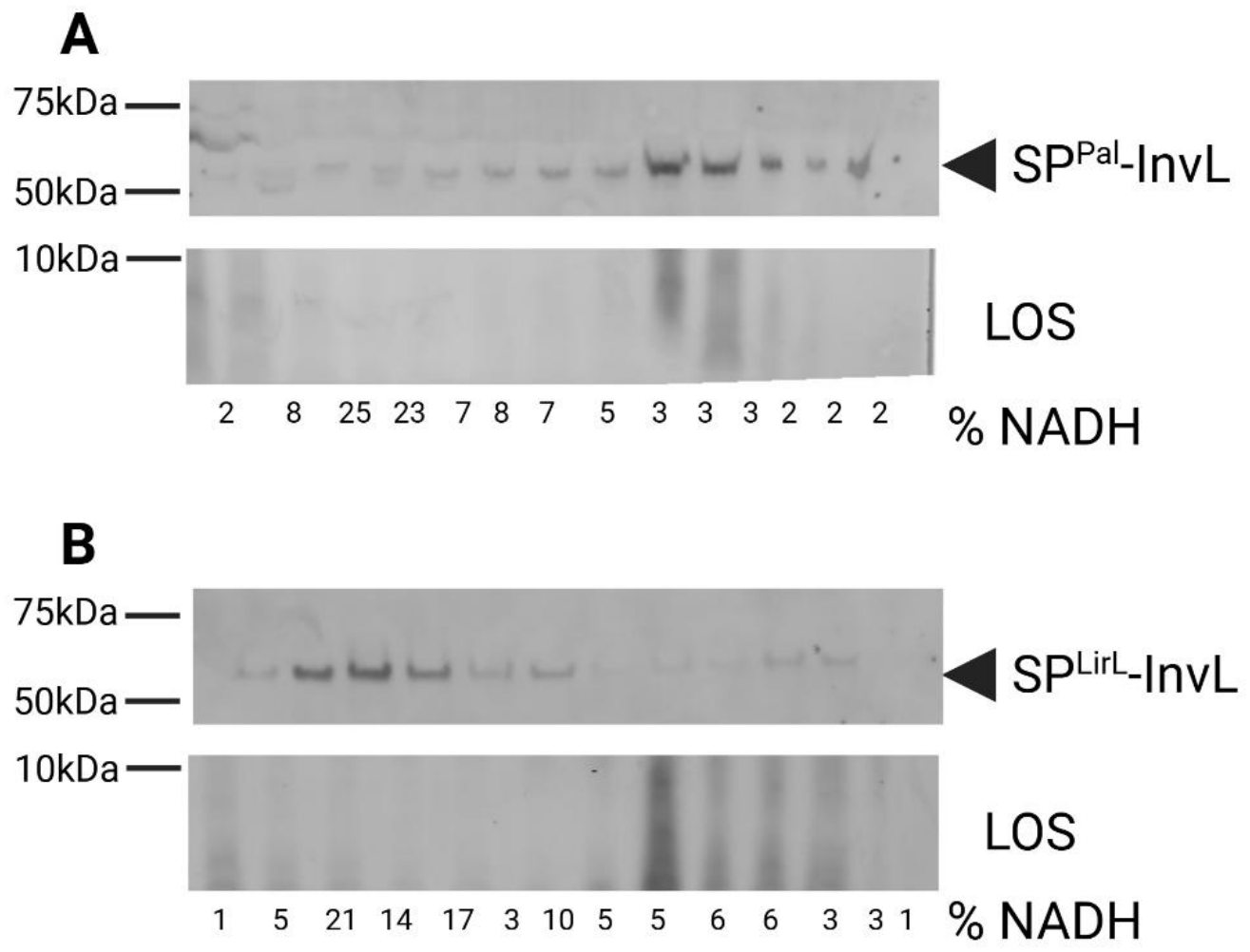
The sorting sequence from Pal or LirL mislocalizes InvL. Total membranes were isolated from WT cells expressing SP^Pal^-InvL-His (**A**) or SP^LirL^-InvL-His (**B**) in the presence of 10 or 0 μM IPTG, respectively, and subjected to sucrose density centrifugation to separate inner and outer membranes. Fractions were collected from the top of the gradient and subjected to SDS-PAGE, transferred to a nitrocellulose membrane, and blotted with anti-His6 antibody. Positions of molecular mass markers and InvL constructs are indicated. As a marker for outer membrane, fractions were also subjected to SDS-PAGE and imaged with Pro-Q Emerald 488 to visualize lipooligosaccharides (LOS) as indicated. As a marker for inner membrane, fractions were assessed for NADH oxidase activity where each fraction is represented as a percent of the total activity of all fractions (% NADH).

### The Localization of Lipoprotein pathway is not involved in InvL biogenesis

Given our findings that InvL remains with the inner membrane in the absence of GspN and that the sorting sequence of Pal mislocalizes InvL to the inner leaflet of the outer membrane, we sought to investigate whether the Localization of Lipoprotein (Lol) pathway influences InvL localization. In *E. coli*, the Lol pathway consists of the inner membrane complex of LolCDE, the periplasmic chaperone LolA, and an inner leaflet outer membrane protein LolB (9). Each of these gene products is essential in *E. coli* but can be deleted in certain genetic backgrounds (9). In *A. baumannii*, LolCDE is replaced by LolDF where the LolF homodimer functions as the LolCLolE heterodimer (8), while LolA and LolB are conserved. Again, these genes are considered essential and indeed LolDF has been shown to be the target of the recently discovered antibiotics fendiline and abaucin (8, 25, 26). To investigate the contribution, if any, of the Lol pathway in InvL localization, we generated an arabinose inducible LolA strain using the PBad promoter from the pN105 plasmid as done previously for the inducible expression of chromosomal genes in *V. cholerae* (27). This is to our knowledge the first example of a genomic incorporated arabinose promoter in *A. baumannii*, but arabinose inducible plasmids have previously been deployed (28). To validate the inducibility of LolA expression, we subjected WT and Pbad::*lolA* strains to standard growth curves in the presence and absence of arabinose (**Figure 3A**). While the WT strain grew to similar levels independently of arabinose, robust growth for the Pbad::*lolA* strain was dependent on addition of the inducer. After establishing the inducibility of LolA, we tested the surface localization of InvL in the presence and absence of arabinose using a proteinase K surface accessibility assay (**Figure 3B**). We were unable to distinguish any difference in InvL surface localization between WT, LolA depleted, or LolA replete conditions. As a control, we blotted against RNAP clearly showing protection of intracellular proteins across our conditions.

**Figure 3.**
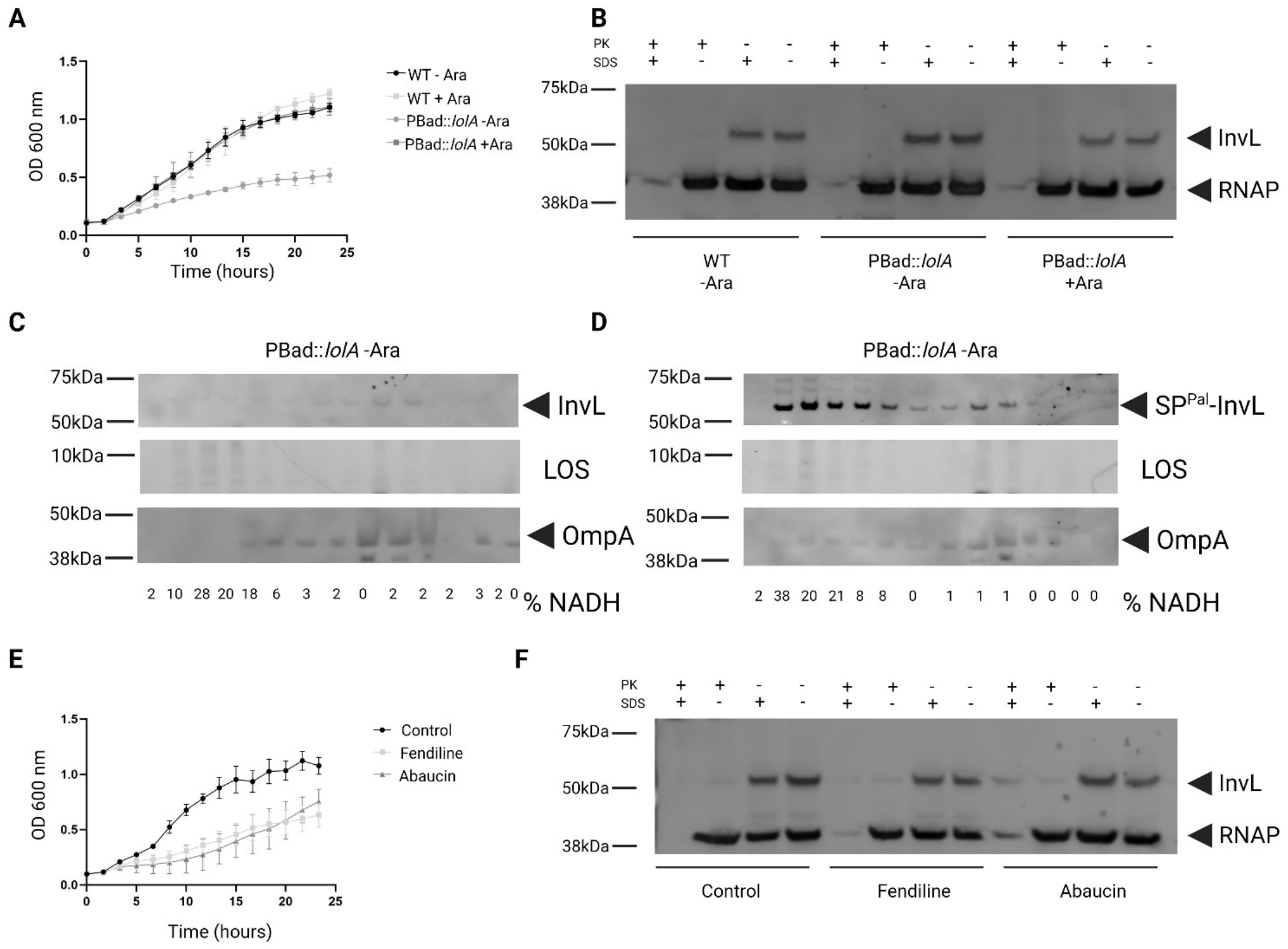
InvL is localized to the cell surface when the Lol proteins are depleted. **A**. Overnight cultures from WT or LolA inducible strains grown in LB were inoculated and grown in LB media in the presence (+ Ara) and absence of arabinose (- Ara). The optical density of the cultures was recorded over time. **B**. Intact cells of logarithmically growing WT or LolA inducible strains expressing InvL-His (50 μM IPTG) were assessed for surface localization of InvL using proteinase K susceptibility with and without prior permeabilization with 1% SDS. As an intracellular control, blots were stained with antibodies against the RNA polymerase α subunit (RNAP). Positions of molecular mass markers, InvL, and RNAP are indicated. A representative blot from two biological replicates is shown. Total membranes were isolated from LolA inducible cells expressing InvL-His (**C**) or SP^Pal^-InvL-His (**D**) in the presence of 10 μM IPTG but absence of arabinose and subjected to sucrose density centrifugation to separate inner and outer membranes. Fractions were collected from the top of the gradient and subjected to SDS-PAGE, transferred to a nitrocellulose membrane, and blotted with anti-His6 antibody. Positions of molecular mass markers and InvL are indicated. As a marker for outer membrane, fractions were also subjected to SDS-PAGE and imaged with either Pro-Q Emerald 488 to visualize lipooligosaccharides (LOS) or blotted with anti-OmpA antibody. As a marker for inner membrane, fractions were assessed for NADH oxidase activity where each fraction is represented as a percent of the total activity of all fractions (% NADH). **E**. Overnight cultures from WT strain expressing InvL-His grown in LB were inoculated and grown in LB media with 50 μM IPTG in the absence or presence of either fendiline (10 μg/mL) or abaucin (5 μg/mL), and the optical density was recorded over time. **F**. Intact cells from logarithmically growing WT strain expressing InvL-His (50 μM) in the absence or presence of either fendiline (10 μg/mL) or abaucin (5 μg/mL), were assessed for surface localization of InvL using proteinase K susceptibility with and without permeabilization with 1% SDS. As an intracellular control, blots were stained with antibodies against RNAP. Positions of molecular mass markers, InvL, and RNAP are indicated. A representative blot from two biological replicates is shown.

To further demonstrate the specific effect, or lack thereof, of LolA depletion on InvL surface localization, we performed sucrose density centrifugation of membranes isolated from Pbad::*lolA* strains expressing either WT InvL or SP^Pal^-InvL after cells had been grown under LolA depletion conditions. Similar to WT cells, InvL was localized in fractions with a greater sucrose density in the Pbad::*lolA* strain (**Figure 3C**). However, unlike WT, when we stained for LOS we did not observe clear enrichment in the outer membrane fractions when LolA was depleted. This is perhaps unsurprising given LolA likely transports lipoproteins required for efficient Lpt-dependent LOS transport to the outer membrane (29). To ensure we could indeed separate inner and outer membrane content under these conditions, we also blotted for the outer membrane protein OmpA as done previously (30) and were able to see enrichment in fractions consistent with WT InvL outer membrane localization. The banding pattern of OmpA for the LolA depleted membrane separation was similar to what we observed for WT cells (**Sup. Figure 3**). We note that researchers were previously able to separate the inner and outer membranes from WT *Neisseria meningitidis* and an LOS mutant strain and did not observe outer membrane protein mislocalization (31). In contrast to WT InvL, when we expressed SP^Pal^-InvL in the Pbad::*lolA* strain, we observed clear inner membrane retention, indicating a dependence of SP^Pal^-InvL on LolA for efficient outer membrane localization (**Figure 3D**).

Given that InvL seems to be trafficked to the cell surface independently of LolA, we sought to determine if other components of the Lol pathway are involved in the biogenesis of InvL. To that end, we took advantage of the recently discovered antibiotics fendiline and abaucin that have been shown to target the LolDF complex (25, 26). We first determined the concentration of each drug that greatly reduced the growth (OD 600 nm of <0.2 after 24 hours) of G414 to be ≤ 20 μg/mL (fendiline) and ≤ 10 μg/mL (abaucin). We next grew G414 expressing InvL in the presence of a DMSO control, 10 μg/mL fendiline and 5 μg/mL abaucin and assessed bacterial growth over time revealing a reduced growth rate (**Figure 3E**). We then analyzed surface localization of InvL for each condition using proteinase K protection assay where we observed efficient surface localization regardless of antibiotic treatment (**Figure 3F**). Collectively, these data suggest that the Lol pathway is not involved in InvL biogenesis.

### The PDZ domain of GspC is specifically required for efficient InvL surface localization

GspN is thought to localize to the inner membrane (32) and is not predicted to span the entirety of the periplasmic space (19). Given the lack of involvement of the Lol pathway for InvL surface localization, we hypothesized that factors in addition to GspN are required during lipoprotein transit across the periplasmic space to avoid unfavorable interactions between the acyl chains of the lipoprotein and the soluble periplasmic space. We reasoned that other T2SS components would likely assist in lipoprotein outer membrane translocation. Of the core components, GspC emerged as a prime candidate. GspC is a single pass transmembrane protein where two flexible linkers connect to an HR and subsequent PDZ domain (16). The HR domain has been shown to mediate interactions with GspD, the secretin embedded in the outer membrane (33) and the transmembrane domain facilitates interactions with inner membrane components such as GspL and GspM of the T2SS complex (33, 34) giving GspC the apparent function of a molecular clamp holding the complex together. The PDZ domain of GspC has been shown to be superfluous for T2SS complex assembly and the secretion of a large portion of effectors: however, it is specifically required for extracellular delivery of a subset of others (16, 35). Further still, PDZ domains are known to mediate protein-protein and protein lipid interactions (36) and we previously demonstrated a direct interaction between the PDZ domain and a surface localized T2SS effector in *V. cholerae* (16). To test the role of GspC and its PDZ domain in InvL surface localization, we evaluated the access of proteinase K to InvL on intact cells from WT, Δ*gspC*, and Δ*gspCPDZ* mutant strains (**Figure 4A**). Upon analysis it was clear that removal of the PDZ domain impaired InvL surface localization, but perhaps not to the extent of complete deletion of *gspC*. To develop a quantitative assay for InvL surface localization, we expressed it as a fusion with the 11 amino acid HiBit tag (PROMEGA) that is recognized in a bipartite fashion by the cell impermeant LgBit protein to reconstitute the NanoLuc luciferase enzyme (**Figure 4B**) (37). This luciferase reconstitution system has been widely deployed in mammalian cell culture and virology research but is just beginning to be used in bacterial work (38, 39) and to our knowledge we present here its first application for surface detection of a bacterial protein in a Gram-negative species. To determine surface localization, LgBit was incubated with intact cells and luminescence was recorded. Separately, the luminescence from sonicated cells was also recorded, and surface localization was presented as percentage signal of intact cells as a fraction of sonicated cells. When InvL-HiBit was expressed in WT, but not Δ*gspD*, Δ*gspN*, or Δ*gspC* mutant cells, a robust signal was detected in absence of sonication (**Figure 4C**) consistent with previous results using the proteinase K accessibility assay (19). In comparison, we observed significantly reduced surface localization of InvL-HiBit, but not a complete loss, when expressed in the PDZ deletion strain indicating an important, but not essential, role for the PDZ domain of GspC in InvL surface localization. We also saw that these results are not simply due to an overall decrease in signal from to InvL-HiBit in each mutant based on raw luminescence readings of sonicated cells (**Sup. Figure 4**). As a control for T2SS complex formation and soluble effector secretion, we also assessed the ability of each mutant to secrete the lipase LipA to the culture supernatant as described previously (13). We observed loss of lipase activity in the Δ*gspD* and Δ*gspC* mutants, but not the Δ*gspN* or ΔPDZ strains (**Figure 4D**), indicating a specific role for the PDZ domain of GspC, in addition to GspN, for InvL surface localization.

**Figure 4.**
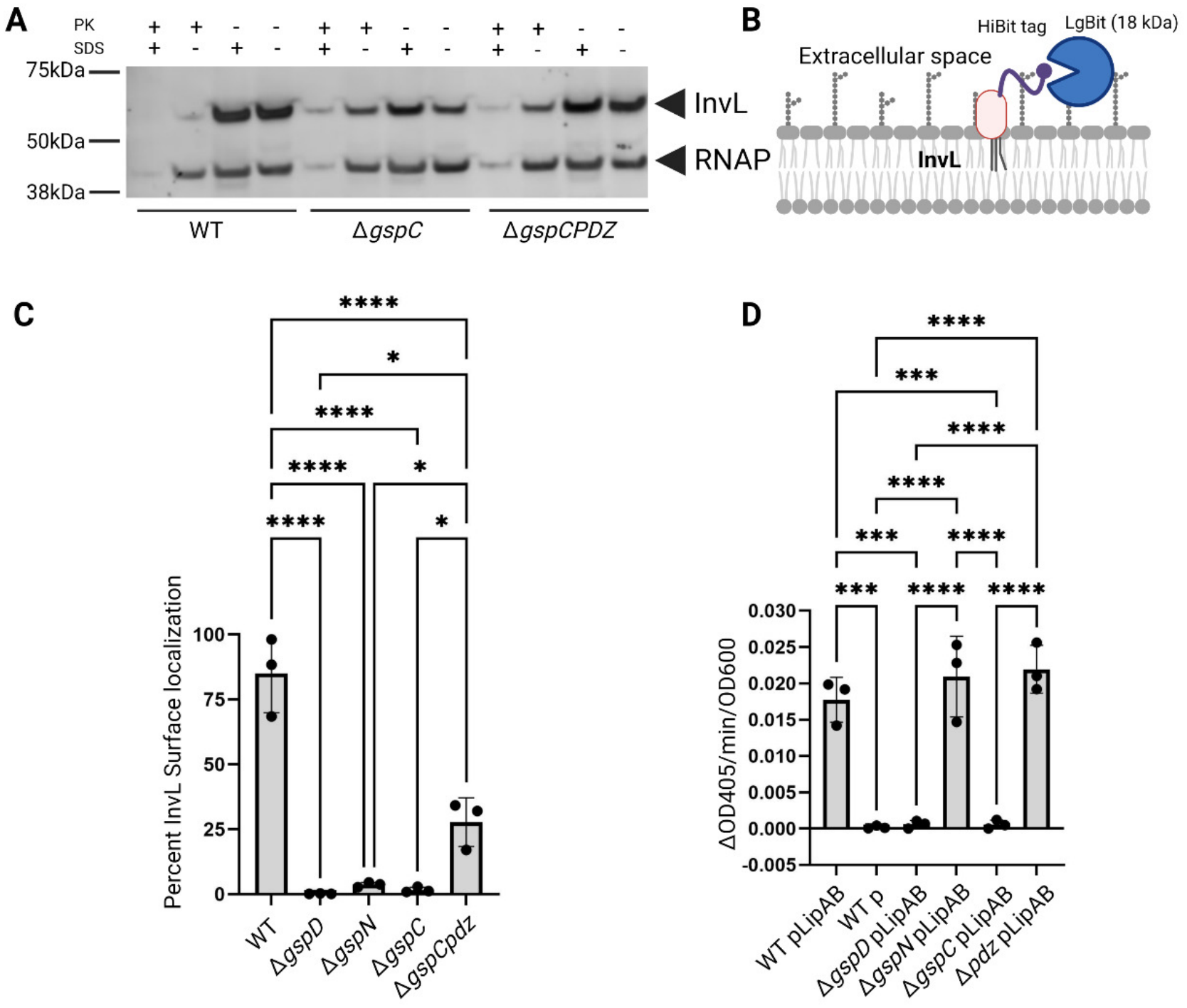
The PDZ domain of GspC is required for efficient InvL surface localization. **A**. Intact cells from overnight cultures of WT and indicated mutant strains expressing InvL-His (50 μM IPTG) were assessed for surface localization using proteinase K susceptibility with and without permeabilization with 1% SDS. As an intracellular control, blots were stained with antibodies against RNAP. Positions of molecular mass markers, InvL, and RNAP are indicated. A representative blot from two biological replicates is shown. **B**. Schematic of NanoLuc enzyme reconstitution of surface-localized InvL-HiBiT and exogenously added LgBiT. **C**. Cells from overnight cultures of WT and indicated mutant strains expressing InvL-HiBit (50 μM IPTG) were assessed for InvL surface localization using the PROMEGA HiBit extracellular detection kit by comparing the signal intensity of intact vs sonicated cells. **D**. Extracellular lipase in culture supernatants of WT and indicated mutant strains expressing LipAB (50 μM IPTG) was determined using 4-nitrophenyl myristate. One-way ANOVA with Tukey’s multiple comparison test was used with * representing *P* < 0.05, *** < 0.001, and **** ≤ 0.0001. Only significant differences are shown.

## Discussion

Lipoproteins destined for the inner leaflet of the outer membrane require dedicated transport machinery and specific mechanisms to accommodate their acyl chains during transit (40-42). Specifically, lipoproteins anchored in the inner membrane require extraction from their membrane environment, shielding or chaperoning of their acyl tail as they cross the soluble periplasmic space, and finally insertion into the inner leaflet of the outer membrane. In *E. coli*, these tasks are carried out by LolCDE, LolA, and LolB, respectively, while LolDF replaces LolCDE in *A. baumannii* (8). For lipoproteins destined for the cell surface, it has remained unclear if their biogenesis pathway initially overlap with the Lol system followed by an additional fourth step comprised of flipping the inserted lipoprotein across the outer membrane (43). An alternative hypothesis is that surface lipoproteins could bypass the Lol transport machinery entirely. While we certainly cannot rule out the possibility of Lol dependent surface lipoproteins in *A. baumannii*, we demonstrate here that a T2SS-dependent lipoprotein does not require the Lol machinery for surface localization. In *Borrelia burgdorferi* a large number of lipoproteins decorate the surface of the outer membrane (10). Transport of these lipoproteins has been at least partially attributed to an LptD homolog, a component of the lipopolysaccharide (LPS) transport machinery. This is especially interesting given the absence of LPS in this organism (44). During preparation of this manuscript, a preprint has further demonstrated that the LPS transport machinery might also be co-opted in *Bacteroides* for lipoprotein surface transport where it seems likely that the Lol pathway might be superfluous to this activity (45). Lipoprotein sorting is thought to be mediated through a sorting sequence C-terminal to the acylated cysteine residue (46). Here, we clearly demonstrate that there are at least three unique types of sorting sequences in *A. baumannii*: an inner leaflet of the outer membrane targeting sequence, a firm inner membrane retention sequence, and a T2SS permissive sequence. In practice, we speculate that these flavors result in inner membrane retention or license for recognition by a cognate transport machinery such as the Lol pathway or the T2SS. For a firm inner membrane retention signal, it has been proposed that residues could either block recognition by LolCDE or, alternatively, stabilize lipoprotein-membrane interactions. (47-49). Given that this signal avoids recognition of two distinct transport pathways, which do not appear to overlap, perhaps a more generalized strategy of increasing the protein-membrane interactions better supports the avoidance signal function, at least in *A. baumannii*. This model would then suggest an affirmative sequence recognition by either the Lol pathway or the T2SS for their respective sorting sequence. Structural work has suggested that a positive interaction occurs between the Lol sorting sequence of lipoproteins, destined for the inner leaflet of the outer membrane, with the LolCDE complex (50), but this hypothesis still requires validation in the case of the T2SS sorting sequence.

We previously demonstrated a specific role for GspN in the transport of lipoprotein effectors, but not soluble ones, via the T2SS (19). Here, we add to this by demonstrating that the PDZ domain of GspC is also required for InvL surface localization. GspC is a tripartite protein with a single pass transmembrane domain, HR domain, and PDZ domain connected by two long flexible linkers (16). GspC is universally required for assembly of the T2SS, but its PDZ domain is not. In some bacteria it is replaced with a coiled-coil domain, and in others it is absent entirely (16). We previously showed that in *V. cholerae* the PDZ domain of GspC is required for a subset of effectors that is transported to the cell surface and showed that this could be due to direct interactions (16). While we do not completely exclude the possibility that the PDZ domain could be involved in the biogenesis of T2SS-dependent lipoproteins indirectly perhaps by recruiting GspN to the T2SS complex or otherwise increasing the transport efficiency, we propose that T2SS-dependent lipoproteins are initially recognized by GspN at the inner membrane before handing off to GspC through the PDZ domain akin to the LolA to LolB transfer in the Lol pathway. Here, the positioning, flexibility, and length of GspC might direct lipoproteins to GspD for outer membrane transport. We favor GspN as an initial recruitment factor given its inner membrane positioning, relative size, as well as its absolute requirement for InvL surface localization. Interactions between GspN or the PDZ domain of GspC with lipoproteins could occur across both acyl tail and the passenger protein. This is supported by the fact that InvL produced without an acyl tail is not secreted (19) and β-lactamase produced with the signal peptidee and sorting sequence of InvL, but not an apparent secretion signal, is retained in the inner membrane (**Figure 1C**).

Given that some InvL is surface localized in the PDZ mutant, additional factors likely play a role in its outer membrane translocation or at least can compensate in the absence of the PDZ domain of GspC. Identification of these additional factors and several outstanding questions are yet to be addressed. Leveraging the T2SS for understanding lipoprotein biogenesis has unique advantages over work on the classical Lol transport machinery or the potential emerging role for the LPS transport machinery in lipoprotein trafficking given that the T2SS is not essential for cell viability and disruption of the system likely does not cause pleiotropic effects observed upon depletion or deletion of these other essential pathways.

## Materials and Methods

### Bacteria strains and plasmids

The *A. baumannii* strain G414 (CP133499) is a modern clinical isolate from the University of Michigan Hospital. The isogenic mutant Δ*gspC* was generated by amplifying ≈ 500 bp of DNA upstream and downstream of *gspC* using primers indicated in **Sup. Table 1** and cloned into pCVD442. Transconjugates in which pCVD442 had recombined into G414 were selected for with carbenicillin and chloramphenicol. The second recombination event was selected for by plating log phase cells on 3% sucrose. Colonies were screened by colony PCR and mutants were confirmed with Sanger sequencing (Genwiz). The Δ*gspCPDZ* was generated in a similar fashion with the indicated primers using our previous data on a Δ*epsCPDZ* mutant in *V. cholerae* to guide the domain cutoff (16). The PBad::*lolA* strain was generated by amplifying ≈ 500 bp of DNA upstream of the predicted *lolA* promoter region and the ≈ 500 bp of DNA downstream starting with the predicted ribosomal binding site. Each fragment was ligated into pJN105 to position the plasmid encoded arabinose inducible promoter upstream of the *lolA* ribosomal binding site. The entire fragment was cloned into pCVD442 and genomic integration was initiated as described above with the inclusion of 1% arabinose throughout growth and selection. Additional strains, plasmids, and primers used in this study are listed in **Table S1**. All polymerase chain reactions (PCR), cloning, and restriction enzyme digestions were done with either SuperFi Platinum polymerase (Fisher), T4 DNA ligase (New England Biolabs), and restriction enzymes from New England Biolabs and primers that were synthesized at IDT Technologies. New plasmid constructs were generated via overlap extension PCR using existing plasmids as template. The plasmid expressing InvL-HiBit was generated from pInvL-His with the indicated primers and pMMB67 Fwd and Rev primers before ligation back into pMMB67. The pSP^InvL^-βlac plasmid was generated with the indicated primers using pInvL-His and pβlac as template before ligation into the kanamycin variant of pMMB67, pMMB960. pMMB67 and pMMB960 constructs were transformed into *E. coli* MC1061 whereas the pCVD442 constructs were transformed into SY327λpir. Triparental conjugation was performed with a helper strain carrying pRK2013 to transfer plasmids into WT and mutant strains of G414.

### Bacterial Growth

Strains were grown on Luria-Bertani (LB) agar/broth (Fisher) with 100 μg/mL of carbenicillin (Sigma) or 50 μg/mL kanamycin when plasmids were present unless otherwise indicated. IPTG was included when indicated. For the PBad::*lolA* strain, arabinose was included at 0.1% for maintenance and was omitted during depletion studies. Growth at 37°C in 96-well plates using an Agilent BioTek LogPhase 600 instrument was monitored optically at 600 nm. Here, overnight cultures were diluted 1/200 before monitoring. Arabinose was added to 0.1% for PBad::*lolA* repleat conditions. For growth inhibition of G414 by fendiline and abaucin, concentrations of 0, 2.5, 5, 6.25, 10, 12.5, 20, 25 40, 50, 80, and 100 μg/mL were used for each antibiotic.

### Sodium dodecyl sulfate-polyacrylamide gel electrophoresis and immunoblotting

Indicated cultures were normalized to an OD 600 of 2.5 before separating cells from culture supernatant by centrifugation at 10,000 x g for 10 minutes. Where indicated, cells suspended in LB were treated without and with 200 μg/mL proteinase K (1) in the presence or absence of 1% SDS at 37°C for 30 min. Phenylmethylsulfonyl fluoride was added at 1 mM to stop the proteinase K digestion. Fractions were analyzed by sodium dodecyl sulfate-polyacrylamide gel electrophoresis and immunoblotting as described previously (51). Antibodies against 6-His (Invitrogen, PA1983B), β-lactamase (Invitrogen, MA120370), and the α subunit of RNAP (Biolegend, 663903) were incubated with membranes overnight at 4 ° C (1:5,000). Antibodies against OmpA (LSBio, LS-C369146-50) were incubated overnight at 4 ° C (1:1000). Following washing, horseradish peroxidase-conjugated goat anti-rabbit immunoglobulin G or goat anti-mouse immunoglobulin G (Bio-Rad, Thermo Fisher) used at 1:20,000 were incubated with the membrane for 1 h. Membranes were developed using ECL 2 Western blotting reagent (Thermo Fisher) and visualized using a Typhoon V variable mode imager system and analyzed with ImageJ imager software. LOS was stained using the Pro-Q Emerald 488 glycostain kit (Thermo Fisher) per manufacturer’s instructions.

### Subcellular fractionation

Overnight cultures of WT and indicated mutant strains were used to inoculate 500 mL of LB and cells were grown to an OD 600 nm of 0.5. Cells were harvested at 10,000 x g for 15 minutes, then resuspended in buffer containing 500 mM sucrose, 10 mM Tris pH 7.5, and 1 mM EDTA. Cells were ruptured with a probe type sonicator and cell debris was removed by centrifugation at 10,000 x g for 15 minutes. After removing the cell debris, the cytoplasmic and membrane content were separated by ultracentrifugation at 100,000 g for 1 hour. The pellet was resuspended in buffer containing 20% sucrose, 1 mM Tris pH 7.5, and 1 mM EDTA before layering on a gradient of 73% - 48.5% - 20% sucrose and centrifuged for 16 hours at 150,000 g as described (52).

### Enzyme assays

Lipase secretion was monitored by determining the lipase activity in culture supernatants from overnight cultures with a spectrophotometric assay using 0.9 mM 4-nitrophenyl myristate in buffer containing 80 mM Tris-HCl pH 8.0, 0.15% Triton X-100 (13, 53) and 4-nitrophenol release over time was monitored at 37 ° C. Values were normalized to the OD 600 nm of the overnight culture. For InvL-HiBit detection, cells were isolated, normalized by OD 600 nm, and half the volume was incubated with HiBit extracellular detection kit (PROMEGA) per manufactures instructions before monitoring the luminescent signal. In parallel, the other half were lysed with a probe type sonicator and luminescent signal was similarly recorded. For a marker of inner membrane content when separating inner and outer membranes, a NADH dehydrogenase assay was performed by monitoring the degradation of NADH to NAD by monitoring the OD at 340 nm (52). For all enzyme essays, measurements were performed in technical duplicates of three biological replicates.

### Figure generation and statistical analysis

Figures were generated with Biorender (BioRender.com). One-way ANOVA with a Tukey’s correction or Two-way ANOVA with Sidak’s correction for multiple comparisons was used as indicated. Results yielding a *P* value of <0.05 were considered statistically significant; values >0.05 were not shown. All calculations were done using GraphPad Prism version 10.0.0 for Windows, GraphPad Software, Boston, MA, USA; https://www.graphpad.com).

## Acknowledgments

This work was, in part, supported by R01AI137085 (to M.S.), F32AI178852 (to C.S.R.) and bridge funding support from the Biomedical Research Council at the University of Michigan Medical School.

